# A contact chemosensory cue prevents futile mating by signaling sexual immaturity

**DOI:** 10.64898/2026.12.15.774379

**Authors:** Hongfei Li, Zhenglin Ren, Fu Cao, Xueguang Zhu, Bao Dong, Shifan Li, Yuanyuan Peng, Richard Benton, Jinjun Wang, Hongbo Jiang

**Author notes:** Correspondence (R.B.), (J.W.), (H.J.). These authors contributed equally to this study (Hongfei Li, Zhenglin Ren).

## Abstract

Across animals, the cost of sexual activity makes it vital that males court reproductively mature females. In insects, males select mates using pheromones produced by mature females, but the identify and detection of chemical signals of sexual immaturity that suppress futile mating are unknown. Here, we discovered such a chemosensory system in the globally invasive oriental fruit fly *Bactrocera dorsalis*, whose males robustly discriminate mature from immature females. We identified 2,4-Di-tert-butylphenol (2,4-DTBP) as a compound abundant on immature females that declines as they mature and which is sufficient to suppress mating by males. 2,4-DTBP is detected as a contact chemosensory signal by labellar neurons expressing the gustatory receptor GR36a. Importantly, *GR36a* mutant males cannot sense 2,4-DTBP nor distinguish mature from immature females. Our results reveal a novel chemical communication strategy in insects that ensures selection of mature mates. Such compounds could potentially be used to control populations of these pests.

## Introduction

In animals, the transition to sexual maturity is a critical life-history event that must be accurately communicated to conspecifics to ensure that the energy-intensive mating behavior is directed toward fertile mates. Most animals utilize chemical signals of sexual maturity, which are produced upon reaching reproductive maturity and actively promote mate attraction and mating.^1–4^ In aquatic environments, male *Petromyzon marinus* release sex pheromone 3kPZS to attract downstream females.^4^ In mammals, male *Elephas maximus* use the pheromone Z7-12:Ac to accurately distinguish the stage of a female’s reproductive cycle, and show a stronger interest in females in the follicular phase.^5^ Similarly, female insects attract males to courtship and mate by producing and releasing sex pheromones that signal maturity. ^3,6–9^ For example, in the fly *Drosophila melanogaster* and cockroach *Blattella germanica*, the concentration of female sex pheromones increases with ovarian development and actively triggers courtship behavior in males.^3,6,7,10,11^

It remains unclear if and how mating is prevented during immature stages. Reproductive maturation involves a lengthy physiological development process, including gonadal maturation, hormonal preparation and significant somatic growth. Depending on the species, the process of reproductive maturation may last for days, weeks or even years.^12,13^ During the pre-reproductive stage, since immature females are incapable of successful reproduction, any mating attempts by males would not only waste energy but also reduce the quality of their own offspring.^14^ This issue raises the question of whether the avoidance of futile mating by males is maintained solely by the absence of attractive sex pheromones or it is actively reinforced by specific inhibitory compounds that suppress male mating behavior. To date, the clearest example comes from mice, in which juvenile mice secrete exocrine secretory peptide 22 (ESP22) in their tears.^15^ When detected by the vomeronasal system, ESP22 potently suppresses sexual behavior in adult males, while its absence increases mating behavior toward juvenile females. Thus, in the absence of attractive sexual pheromones during juvenile stage, ESP22 plays an active role in preventing premature mating in mammals as an indicator of immaturity. Pheromones that inhibit mating have also been reported in insects. In the moth *Helicoverpa armigera*, immature females on day 2 after eclosion release a pheromone antagonist Z11-16:OH to regulate optimal mating time.^16^ However, the existence and identity of sexual immaturity-specific chemical signal that persist throughout the immature stage and are capable of suppressing male mating behavior have long remained elusive in insects.

The oriental fruit fly, *Bactrocera dorsalis*, is one of the most destructive and invasive fruit pests due to its high reproductive capacity and strong adaptability.^17,18^ Its slow sexual development makes it an excellent insect model for studying immature chemical signals. As in mammals, sexual maturation in female *B. dorsalis* exhibits a distinct temporal pattern, requiring a relatively long period to reach sexual maturity before mating behavior begins.^11,19^ Ovarian maturation in *B. dorsalis* is completed at approximately 10 days post-emergence, coinciding with attractive sex pheromone synthesis. This contrasts with the rapid maturation of *D. melanogaster*, whose females can mate less than a day after emergence.^20^ Thus, the extended period of sexual immaturity in *B. dorsalis* provides excellent temporal resolution for studying the presence and characteristics of sexual immaturity signals.

## Results

### Males avoid mating with reproductively immature females to prevent reproductive costs

To investigate whether *B. dorsalis* males can recognize the sexual maturity status of females when making courtship decisions, we used an assay in which a single, reproductively-mature male fly was provided with two different females, and his courtship behavior recorded (Figure 1A). When offered a choice between a 3-day-old female (reproductively immature) and a 9-day-old female (reproductively mature), males significantly preferred to court mature females over immature females (Figure 1B).

**Figure 1.**
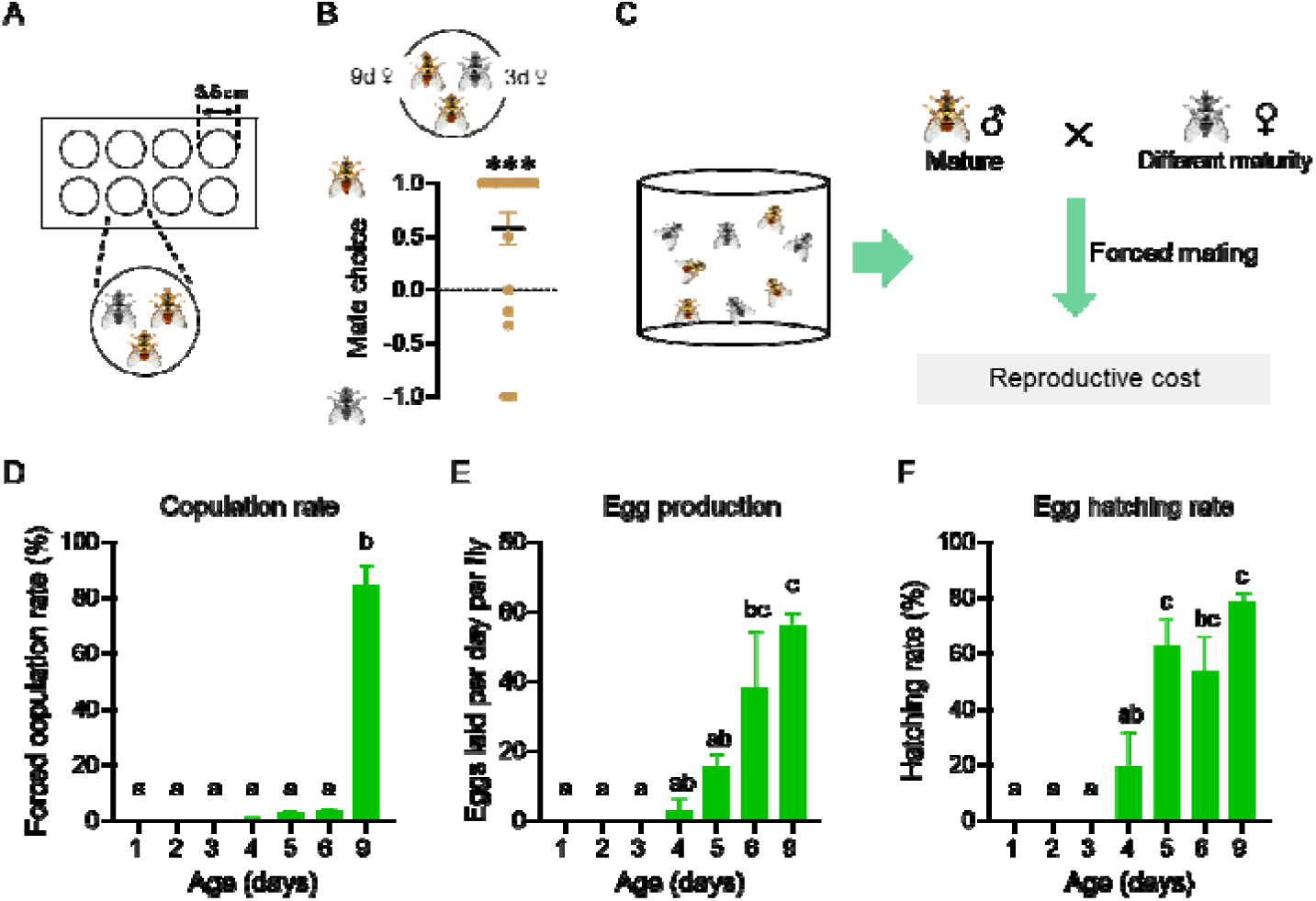
*B. dorsalis* males avoid mating with immature females to reduce fitness costs. (*A*) Schematic of the mate choice assay device. (*B*) Mate choices of male *B. dorsalis* between 3-day-old (reproductively immature) females and 9-day-old (reproductively mature) females. Mate choice = (number of copulation attempts with mature females − number of copulation attempts with immature females)/total number of copulation attempts. *n* = 24. One sample *t* test was used to analyze male mate choice. \*\*\**P* < 0.001. (*C*) Schematic of the fitness consequence measurement design. (*D*) Forced copulation rates of males with females of different maturity stages. (*E*) Egg production of females of different maturity following forced mating. (*F*) Egg hatching rates of females of different maturity following forced mating. *n* = 3–5. Data are means ± SE. Different lowercase letters indicate significant differences between treatments (one-way ANOVA followed by Tukey’s multiple comparisons test, *P* < 0.05).

We next investigated the fitness consequence of males’ selection of females at the appropriate maturity stage. Because males do not naturally prefer to mate with immature females, we housed sexually mature males and females of specific ages at high density in a single chamber to attempt to force mating (Figure 1C). The rate of successful mating between males and immature females was very much lower than that with sexually mature females, and males did not mate at all with 1-3-day-old females (Figure 1D). Moreover, egg production and hatching rate of successfully mated immature females was lower than that of sexually mature females (Figure 1E–F). These results indicate that the selection of unsuitable female mates by male *B. dorsalis* entails a high reproductive cost.

### Immature females produce a courtship inhibitory signal

Mature females have a variety of sex pheromones to attract males ^11^. To test whether the preference for mature females is attributable to sex pheromones from mature animals, we offered males a choice between mature females and immature females perfumed with body extracts from mature females (Figure 2A). Males still significantly preferred mature females (Figure 2B), suggesting that immature females produce a courtship inhibitory signal. We therefore offered males a choice between mature females and mature females perfumed with body extracts from immature females. Here, males significantly preferred the untreated mature females (Figure 2C). Together, these results indicate that males can recognize and avoid mating with immature females through one or more chemicals on their bodies.

**Figure 2.**
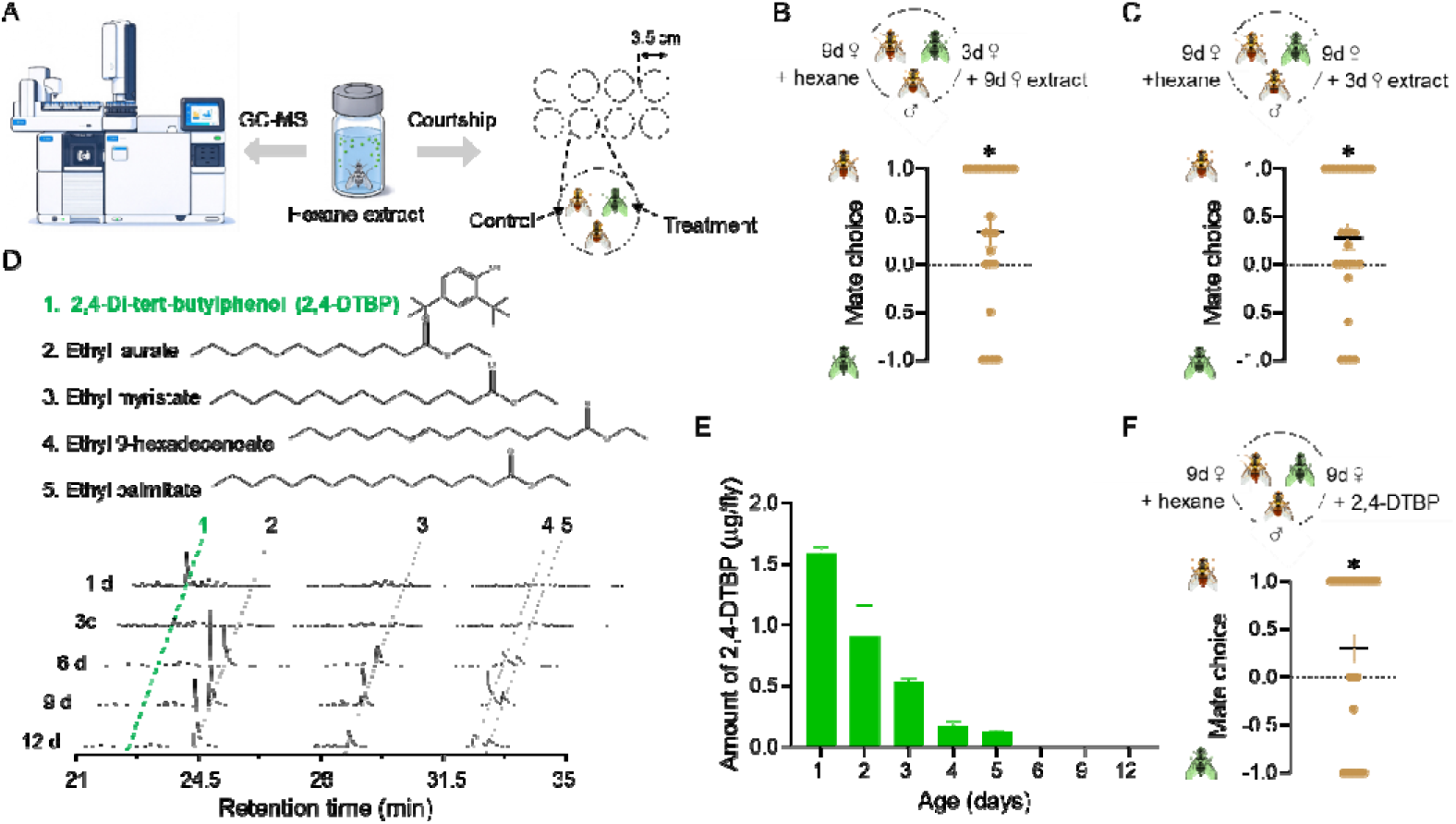
2,4-DTBP on immature females mediates mate choice. (*A*) Mate choice and GC-MS assays workflow. (*B*) Mate choices of male *B. dorsalis* between mature females and immature females perfumed with body extracts from mature females. *n* = 24. (*C*) Mate choices of male *B. dorsalis* between mature females with and without body extracts from immature females. *n* = 28. One sample *t* test was used to analyze male mate choice. The body extract was used at a dose equivalent to the amount obtained from a single fly. (*D*) Total ion current chromatograms of hexane extracts from females of different maturity in a laboratory population. Peak numbers correspond to the identified compounds. (*E*) Quantification of 2,4-DTBP in females of different maturity in laboratory population. *n* = 3. (*F*) Mate choice of male *B. dorsalis* between mature females and mature females perfumed with 1.5 μg 2,4-DTBP. *n* = 42. One sample *t* test was used to analyze male mate choice. \**P* < 0.05.

### 2,4-DTBP on immature females mediates male mate avoidance

To identify chemicals on immature females that suppress male courtship, we collected body extracts from females of different maturity states and analyzed them by gas chromatography-mass spectrometry (GC-MS) (Figure 2A). We observed one compound, 2,4-Di-tert-butylphenol (2,4-DTBP), that was consistently present in immature females and declined to undetectable levels as they began reproductive development (Figure 2D–E). By contrast, four compounds that act as courtship-promoting pheromones^11^ gradually increased in concentration after 2,4-DTBP disappeared, peaking at full reproductive maturity (Figure 2D–E). We then investigated whether 2,4-DTBP can modulate mate choices by offering males a choice between mature females and mature females perfumed with 2,4-DTBP, finding that males significantly preferred untreated mature females (Figure 2F). These results point to 2,4-DTBP as a candidate mediator of mate choice in *B. dorsalis*.

### 2,4-DTBP activates labellar basiconic sensilla

To determine the sensory basis of 2,4-DTBP detection, we first tested antennal neuronal responses to this chemical by electroantennography. Male antennae showed only very weak activity (Figure S1A–B). Consistently, males exhibited no significant olfactory avoidance of 2,4-DTBP in a two-trap assay (Figure S1C–D). Furthermore, male mutants for the olfactory co-receptor *ORCO* (which likely lack the function of the entire Odorant Receptor repertoire^21^) still significantly preferred untreated mature females over those treated with 2,4-DTBP (Figure S1E). Moreover, *ORCO* mutants showed an overall lower courtship rate, consistent with impaired perception of attractive volatile pheromones (Figure S1F). Together, these results suggest that 2,4-DTBP is not detected via the olfactory system.

We next explored whether 2,4-DTBP could be sensed via contact chemosensation. As part of the courtship routine, *B. dorsalis* males lick the female’s genital region with the proboscis – rather than tapping her abdomen with their legs, as in drosophilids^22^ – which serves as a crucial step in assessing a potential mate.^11^ We therefore used tip-recordings of the electrophysiological responses of neurons within four types of labellar sensilla (basiconic, chaetic, trichoid and microtrichoid) to identify those sensitive to 2,4-DTBP (Figure 3A and Figure S2). We found strong, dose-dependent neuronal responses in a subset of basiconic sensilla that occupies stereotyped positions (Figure 3B–C), but not in any other sensillar class (Figure S2).

**Figure 3.**
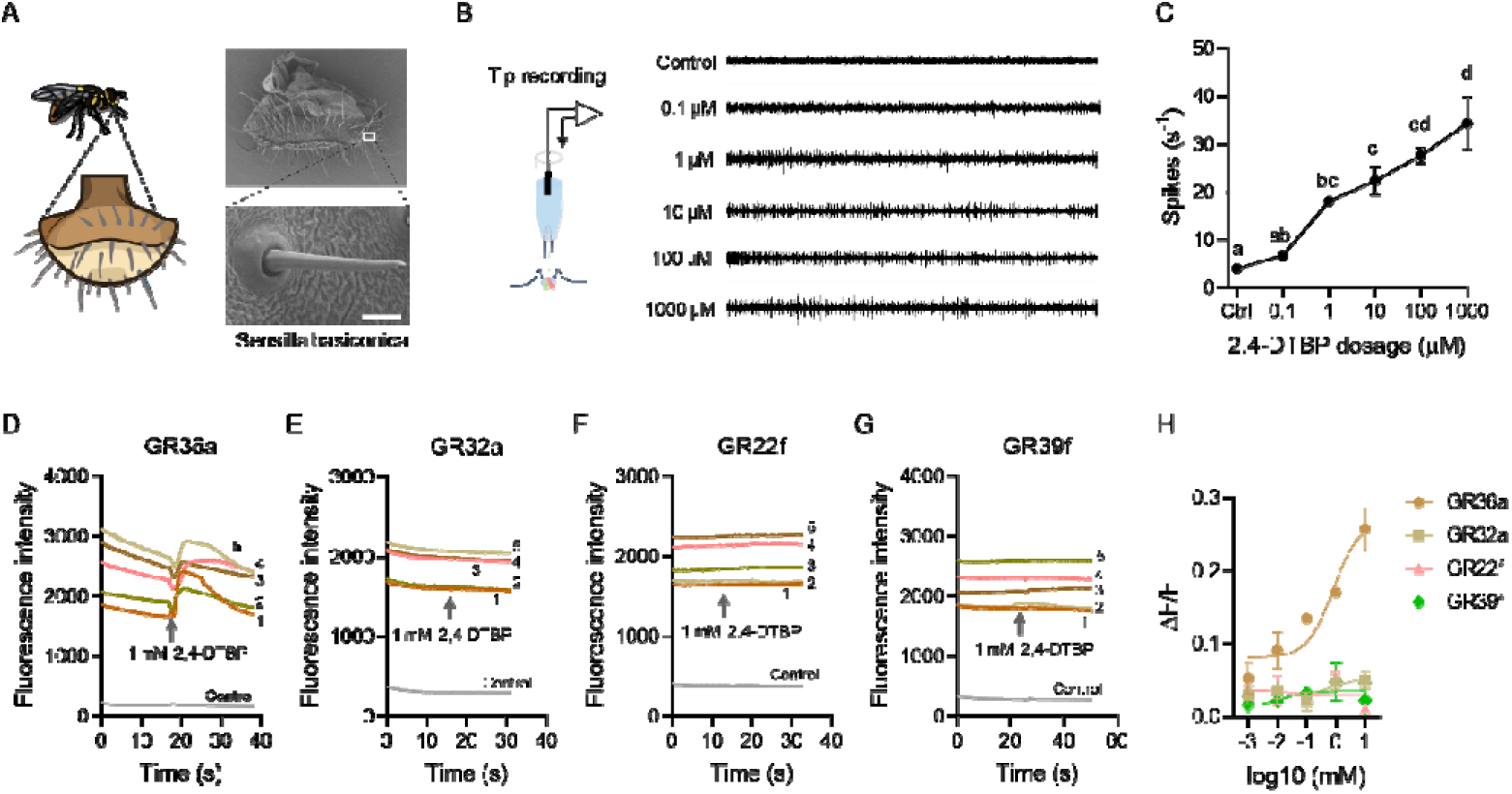
Gustatory receptor GR36a detects 2,4-DTBP. (*A*) Scanning electron micrographs of the *B. dorsalis* labellum. The labellum of *B. dorsalis* is at the end of its proboscis and has two lobes. Each lobe contains four types of taste sensilla (basiconic, chaetic, trichoid, and microtrichoid). (*B*) Representative spike traces of basiconic sensilla in response to 2,4-DTBP. Scale bar, 4 μm. (*C*) Responses of basiconic sensilla to 2,4-DTBP at different concentrations in wild-type flies. *n* = 8 for each condition. Data are means ± SE. Different letters indicate statistically significant differences between groups. One-way ANOVA followed by Tukey’s multiple comparisons test, *P* < 0.05. (*D–G*) Changes in fluorescence intensity of cells expressing GR36a (*D*), GR32a (*E*), GR22f (*F*), and GR39f (*G*) following stimulation with 1 mM of 2,4-DTBP. The colored traces labeled 1, 2, 3, 4, and 5 come from five representative cells. (*H*) Dose-response curves to 2,4-DTBP of cells expressing the indicated GRs. Data are means ± SE, *n* = 3.

### Identification of GR36a as a candidate receptor for 2,4-DTBP

To identify candidate 2,4-DTBP receptors, we surveyed a proboscis bulk RNA-sequencing dataset for expression of *Gustatory Receptor* (*GR*) genes.^23^ Only six of the 60 *GR* genes encoded in the *B. dorsalis* genome exhibited FPKM values >1 in the proboscis: *GR5a*, *GR22f*, *GR32a*, *GR36a*, *GR39f* and *GR43a* (named after their closest paralogs in *D. melanogaster*) (Figure S3). Among these, GR5a and GR43a have been characterized as sweet taste receptors in *B. dorsalis*,^23^ making them unlikely candidates for mediating detection of a courtship-inhibiting chemical. The four remaining GRs have not been characterized in *B. dorsalis* but are related to “bitter” receptors in *D. melanogaster*, which mediate aversive behaviors.^24^

We expressed these four receptors individually in HEK293 cells to determine whether any could mediate response to 2,4-DTBP using calcium imaging. Only GR36a-expressing cells responded to 2,4-DTBP (Figure 3D–H and Figure S4), in a dose-dependent manner (Figure 3H). These observations support the candidacy of GR36a as receptor for 2,4-DTBP.

### *GR36a* mutants lose avoidance of 2,4-DTBP

To test the in vivo requirement for GR36a, we generated *GR36a* null mutants by CRISPR/Cas9 genome-editing (Figure 4A–C and Figure S5). Single-sensillum recordings of those same 2,4-DTBP-responsive basiconic sensilla in homozygous mutant flies revealed complete loss of 2,4-DTBP-evoked responses (Figure 4D–E). Together with the heterologous expression data described above, these results indicate that GR36a is necessary and sufficient for detection of 2,4-DTBP.

**Figure 4.**
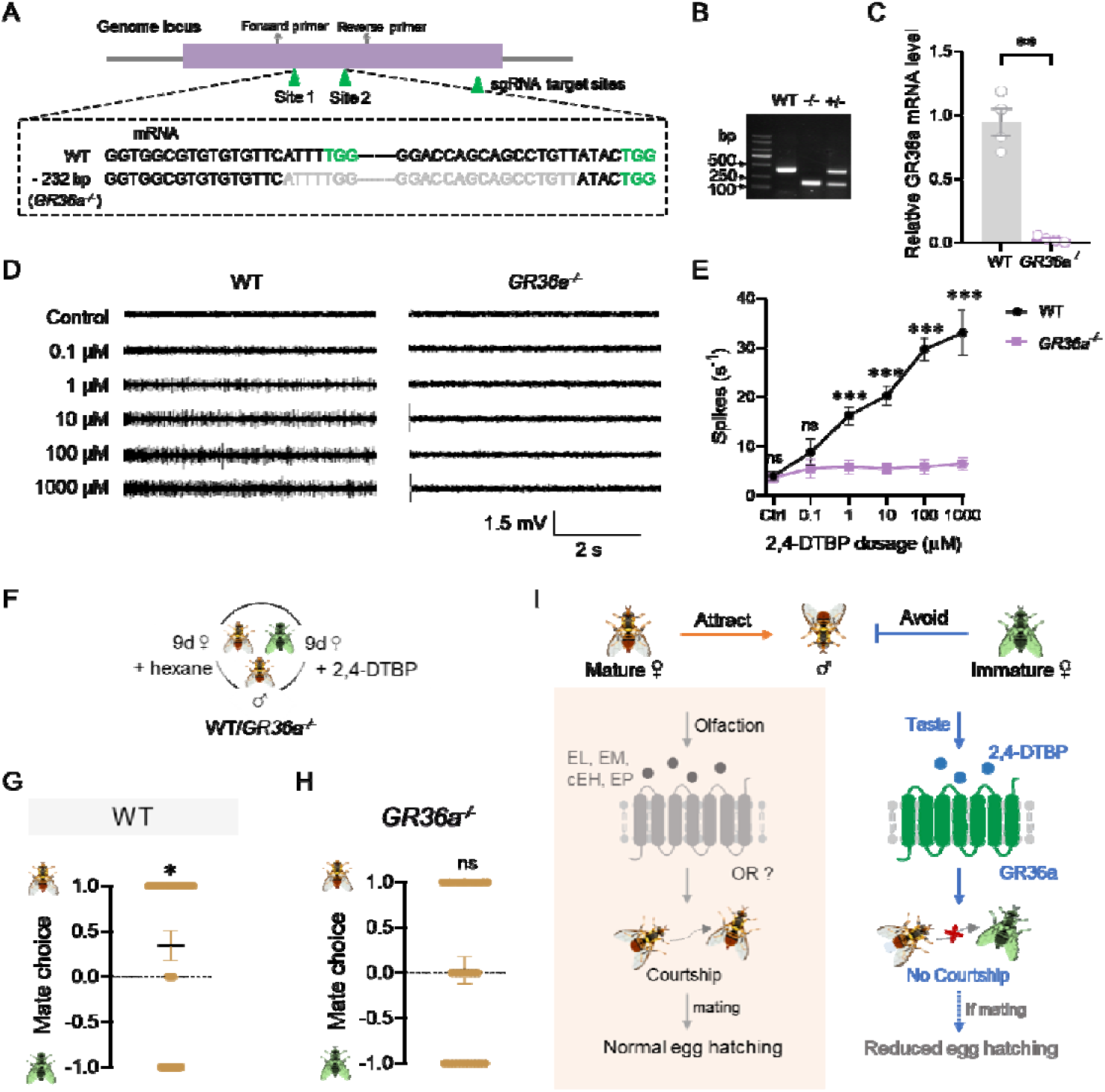
GR36a mediates 2,4-DTBP-dependent male mate avoidance. (*A*) Schematic of the *GR36a* gene, showing the two guide RNA (sgRNA) target sites. The *GR36a* gene has only one exon, shown as a purple box. A 232-bp deletion was chosen to generate *GR36a* null mutants. The protospacer adjacent motif (PAM) is highlighted in green. (*B*) PCR validation of *GR36a* mutants. (*C*) CRISPR-Cas9-directed mutagenesis of *GR36a* eliminated *GR36a* expression. *GR36a* mutants showed no *GR36a* mRNA expression, as determined by qRT-PCR. *n* = 4. (*D*) Representative spike traces of wild-type and *GR36a* mutant basiconic sensilla in response to 2,4-DTBP at different concentrations. (*E*) Responses of basiconic sensilla to 2,4-DTBP at different concentrations in wild-type and *GR36a* mutant flies. *n* = 8 sensilla for each condition. Data are plotted as means ± SE. Unpaired *t* test. (*F*) Schematic illustration of the mate choice assay. (*G*) Mate choice of wild-type males between 9-day-old and 9-day-old female perfumed with 1.5 μg 2,4-DTBP. *n* = 32. (*H*) Mate choice of *GR36a* mutant males between 9-day-old and 9-day-old female perfumed with 1.5 μg 2,4-DTBP. *n* = 33. One sample *t* test was used to analyze male mate choice. \**P* < 0.05, \*\**P* < 0.01, \*\*\**P* < 0.001, ns, not significant. (*I*) The strategy in the chemical ecology of mating behavior to ensure reproductive success in *B. dorsalis*.

Finally, to determine the behavioral role of this receptor, we tested *GR36a* mutant males in the mate preference assay pairing mature females with or without treatment with 2,4-DTBP. In contrast to wild-type flies, which preferred untreated females, *GR36a* mutants did not distinguish the females (Figure 4F–H). However, *GR36a* mutants displayed courtship rates, latency to courtship and copulation rates that were not significantly different from wild-type controls (Figure S6), suggesting that *GR36a* only has a role in discrimination of this maturity signal. These results indicate that GR36a is the essential receptor for male avoidance of immature females through recognition of 2,4-DTBP.

## Discussion

In this work, we have identified an aversive signal, 2,4-DTBP, that actively suppresses sexual behavior of male *B. dorsalis* towards immature females (Figure 4I). Our results suggests that the transition to sexual maturity depends not only on the acquisition of attractants but also on the disappearance of aversive signals of immaturity.

Signals of sexual immaturity might be widespread among animals, although they are not necessarily chemical in nature. For example, a recent study showed that female acoustic signaling of sexual immaturity depresses male courtship in *D. melanogaster*,^25^ suggesting that this species employs a non-chemical alternative strategy to signal sexual immaturity. One possible reason for the use of different types of signals is the duration of the sexual maturation cycle. Slow-maturing animals, such as *B. dorsalis* have ample time to regulate the onset and cessation of chemical signals that indicate sexual maturity. By contrast, in fast-developing *D. melanogaster*, in which females reach sexual maturity within one day of emergence,^20^ this function might have been replaced by alternative strategies.

The chemosensory mechanisms that prevent males from courting immature females remain poorly understood. Our data indicate that male *B. dorsalis* suppress courtship toward immature females via the gustatory receptor GR36a. This assigns a behaviorally relevant function to GR36a, for which no natural ligand had previously been identified. In *D. melanogaster*, GR36a is expressed in aversive (or “bitter”) neurons,^24^ consistent with an inhibitory behavioral role. Another bitter neuron-expressed receptor, GR32a, has been shown to suppression courtship of other males and heterospecific males.^22,26^ These observations lead us to speculate that chemicals associated with sexual immaturity might also exist in *D. melanogaster* and that GR36a could contribute to detecting them.

An important open question is the origin of 2,4-DTBP, which is chemically distinct from the long-chain hydrocarbon pheromones of insects. 2,4-DTBP is a common secondary metabolite produced by various microorganisms,^27,28^ raising the intriguing possibility that 2,4-DTBP in *B. dorsalis* is not an insect-produced pheromone but rather a microbial metabolite secreted during the development of *B. dorsalis*. The use of microbial metabolites as indicators of sexual maturity has precedent in insects, regulating behaviors such as aggregation, mating, and host selection.^29–31^ In *Locusta migratoria*, a microbiota-derived volatile, 2,4,6-trimethylpyridine (2,4,6-TMP), coordinates communal oviposition in gregarious females while simultaneously deterring egg predators. 2,4,6-TMP is synthesized by the egg-associated bacterium *Enterobacter roggenkampii*.^32^ Coincidentally, a microbiota-derived volatile, guaiacol, coordinates immunity and cannibalism in *L. migratoria*. Guaiacol is synthesized by haemolymph symbiont *Enterobacter hormaechei*.^33^ Future analysis of axenic *B. dorsalis* will be necessary to determine whether the presence of 2,4-DTBP requires the presence of microbes and, if so, the mechanism determining its gradual decline during insects’ sexual maturation.

Given its behavioral control efficacy, 2,4-DTBP is a highly promising candidate compound for semiochemical-based behavioral modulation. Indeed, if 2,4-DTBP in *B. dorsalis* is of microbial origin, this would have important implications for its scalable production, for example, through microbial fermentation or engineered microbial systems, facilitating the large-scale availability 2,4-DTBP (or its analogs) for field use. More broadly, microbial metabolites with behavioral regulatory activity are increasingly recognized,^32–34^ and exploring their industrialization and application is both promising and necessary. The *B. dorsalis* 2,4-DTBP system could thus serve as an application paradigm for translating such metabolites into pest management.

## Materials and methods

### Insects

The wild-type oriental fruit flies were originally collected from Hainan province, China in 2008 and were reared in the laboratory (27.5 ± 0.5°C, 75 ± 5% relative humidity, 14-h photoperiod). Larvae and adults were fed with artificial food as previously described.^35^

### Mate choice assays

All mate choice assays were performed according to a previously published method^9^, with modifications. Briefly, choice assays were conducted in the mating chambers (diameter: 3.5 cm; height: 1.5 cm per layer). The virgin females and males were cold anesthetized at -20°C for 1 min. Subsequently, one male and two females were introduced into the mating chamber, with the sexes separated by a removable transparent film. After 1 h acclimation, the film was removed to allow the male and females to get in contact, and mating behavior was recorded by a video camera for 15 min. One of the females was marked with a small white dot on its thorax to distinguish the two females. We used this mark to determine which female the male attempted to mate with, and counted the male’s choices in each mating chamber.

### Identification of compounds

For body extracts preparation, ten female adults were immersed in 1 mL of hexane and shaken gently for 2-3 h at room temperature. Then, the hexane extract was dehydrated by running through a Na_2_SO_4_-filled Pasteur pipette, filtered through a 0.22 μm nylon 66 membrane, and transferred to a 1.5 mL glass vial. The final concentration of 60 ng/μL of methyl eugenol was added to the assay solution as an internal standard.

The body extract was analyzed by Agilent 5977B mass spectrometer detector (MSD) coupled with an Agilent 7890B GC equipped with an HP-5MS capillary column (30 m × 0.25 mm ID, 0.25 μm film, 19091S-433, Agilent). One microliter of sample was injected into a 260°C inlet operating. The GC oven temperature program was held at 50°C for 2 min, increased to 260°C at 5°C/min, and finally held at 260°C for 10 min. The injection was at split less mode, helium was used as a carrier gas at a constant flow rate of 1 mL/min, and positive electron ionization at 70 eV with ion source at 230°C was used in the MSD. In addition, the retention times and mass spectra of 2,4-DTBP were compared with those of purchased authentic standards to confirm the identity of this chemical. The experiments were performed in triplicate.

### Electroantennograms

Electroantennograms were used to record the stimulus-dependent changes in the electrical potential summed over the whole antenna. Antennae of reproductively mature and immature male flies were tested for 2,4-DTBP sensitivity in the evening (9-11pm). Experiments for circadian rhythmicity determination of the EAG were performed in the morning (9-11am) and in the evening (9-11pm), respectively.

For electroantennograms, the procedure was similar to previous study.^36^ Briefly, the head (including the antennae) of fly was excised and a glass capillary filled with 0.9% NaCl was inserted into the cut end as the reference electrode. The tip of an antenna was placed into another glass capillary filled with 0.9% NaCl as the recording electrode. The reference electrode was connected to a grounding electrode, while the recording electrode was connected to a 10× high-impedance DC amplifier (Syntech; The Netherlands). The signal was then sent to an analog/digital converter (IDAC-4, USB, Syntech) and transferred to a computer. Finally, the data were analyzed and saved by using GC-EAD software (Syntech). A filter paper strip (3 × 0.75 cm), loaded with 10 μL of the odor solution or body extract, was placed into a pipette and delivered a stimulus into a constant, humidified airstream flowing at 100 ml/min by a stimulus controller (Syntech, Hilversum, Netherlands). Two stimuli were made for 0.5 s duration with a 30 s interval. Average EAG response, as shown by mV changes, was used for the calculation.

### Two-trap assays

Two-trap assays were performed according to previously published methods with modifications ^21^. Briefly, the assay was performed in a 30 cm × 30 cm × 30 cm transparent cage with two glass vials (diameter: 5 cm; height: 10 cm) placed diagonally on the bottom of the cage. The tops of the vials (traps) were closed with a cap which had been pierced with a 1000 μL pipette tip, and the tip of the pipette was cut off to ensure flies could access the vial from the pipette. A 7.5 × 1 cm filter strip was placed in each vial. In the control vial, filter strip was loaded with a mixture of 400 μg EL, 140 μg EM and 80 μg EP (approximately equal to the amount of sex pheromone from 20 female adults). In the treatment vial, the filter paper was loaded with the same amount of pheromone as the control vial and 30 μg of 2,4-DTBP (approximately equal to the amount in 20 female adults). Groups of 40 adult males (10-15-day-old) were introduced into the cage, and each group contained three replicates. Experiments were started at 9pm and flies collected in each vial were counted after 12 h. Choice rate was calculated by dividing the number of flies in each vial by the total number of flies introduced.

### Scanning electron microscopy and tip recording

Proboscises of male *B. dorsalis* were ultrasonically washed in phosphate-buffered saline (PBS) (five 3-min washes). The proboscises were then fixed in 4% paraformaldehyde at 4°C for 48 h, and dehydrated in a graded ethanol series (30, 50, 70, 80, 90 and 100%, 15 min each). Subsequently, the proboscises were air-dried for 12 hours. Proboscis sensilla were scanned using field emission scanning electron microscopy (Sigma 500, Zeiss).

Single sensillum recordings were performed with the tip-recording technique.^37,38^ Briefly, flies were immobilized in pipette tips, and the male proboscis was placed in a stable position on a glass coverslip. Both the reference electrode and the recording electrode were consisted of fine glass pipettes. The reference glass electrode, filled with 0.9 % sodium chloride solution, was inserted into the fly’s eye. The recording glass electrode was filled with 2,4-DTBP solution and connected to an amplifier with a silver wire. This pipette performed the dual function of recording electrode and container for the stimulus. Recording started the moment the glass capillary electrode was brought into contact with the tip of the sensillum. Signals were amplified (10×; Syntech Universal AC/DC Probe; http://www.syntech.nl), sampled (10,667 samples/s), and filtered (100–2000 Hz with 50/60 Hz suppression) via a USB-IDAC connection to a computer (Syntech). Action potentials were extracted using Syntech Auto Spike 32 software. Responses were quantified by counting the number of spikes generated over a 6 s period after contact.

### Heterologous functional expression of GRs

GRs were heterologously expressed Flip-In T-REx293 cell line (ThermoFisher), which were cultured in Dulbecco’s modified Eagle medium (DMEM, 11995065, Gibco, Thermo Fisher Scientific, USA) containing 10% Fetal Bovine Serum (FBS, 10091148, Gibco) and 1% penicillin-streptomycin-Amphotericin B solution (C0224-100 ml, Beyotime) with 5% CO2 at 37°C. Cells for transfection were seeded onto a 96-well black well plate (165305, Thermo Fisher Scientific, USA). Approximately 50%–70% confluent cells were transfected by 2 μg pcDNA3.1 plasmid containing respective gustatory receptors of *B. dorsalis* using TransIT®-LT1 Transfection Reagent (MIR 2300, Mirusbio) for 24 h. The cell line from ThermoFish (Cat#R78007) were generously supplied to us by Dr. Yoonseong Park (Kansas State University).

For calcium imaging experiments, the culture media was replaced with 100 μL of 2.5 μM Fluo-4 AM (F14201, Invitrogen) and incubated at 37°C with 5% CO2 for 1 h. Subsequently, after another 30 min of incubation at room temperature, the culture media containing Fluo-4 was removed, and the cells were washed three times with Hanks’ balanced salt solution (HBSS; 14065056, Gibco, Thermo Fisher Scientific, USA) in order to fully remove the Fluo-4 residue. Then, 99 ul of HBSS was added to each well and plate was placed in the dark at RT to be tested. Finally, 1 μL of test odor was added to each well and fluorescence immediately was measured for at least 80 s. Finally, images were captured by a Zeiss Observer 7 inverted microscope (Carl Zeiss, Jena, Germany). Test odors were dissolved in dimethylsulfoxide (DMSO, ST038-100ml, Beyotime) and prepared five final concentrations: 0.1, 1, 10, 100 and 1,000 μM. the fluorescent ratio (ΔF/F) was calculated as peak intensity divided by basal intensity (intensity before ligand perfusion). For all experiment, the response to DMSO was used as negative control.

### Genome editing and mutant screening

We confirmed the identity of *GR36a* in the *B. dorsalis* genome and used the i5k Workspace@NAL (https://i5k.nal.usda.gov/) to identify two sgRNA target sites within the transmembrane region of this intronless gene. *In vitro* synthesis of single guide RNA was performed as previously described.^39^ In brief, the suitable target sites of *GR36a* was searched by CasOT,^40^ and the corresponding single guide RNAs (sgRNAs) were synthesized *in vitro* and purified using a GeneArt™ Precision gRNA Synthesis Kit (Invitrogen, Thermo Fisher Scientific, Waltham, MA, USA). The sgRNAs and Cas9 protein (Invitrogen) were gently pipetted and mixed in nuclease-free water to form a mixture of 300 ng/μL sgRNAs and 300 ng/μL Cas9 protein. Eggs collected within 20 min of oviposition were injected within 2 h with the mixture of sgRNAs and Cas9 protein using an IM300 Electric Microinjector (Narishige, Tokyo Japan). The injected eggs were incubated at 27.5 ± 0.5°C and 75 ± 5% relative humidity for hatching. The two sgRNAs were injected with Cas9 protein into 153 eggs (<2 h of age) and produced 40 G0 adults. We select a *GR36a* null mutant (*GR36a^−/−^*) with a 232-bp deletion, resulting in a frameshift that resulted in a premature stop codon (Figure S5).

Heterozygous G1 offspring were obtained by crossing 9-day-old virgin adults (G0) with wild-type flies of opposite sex. Suitable mutant G1 (*GR36a^+/-^*) were backcrossed to wild-type flies for at least five generations, then homozygous mutant flies (*GR36a^-/-^*) were obtained by self-crossing. Genomic DNA was extracted from individual flies (G0) or a single hind leg (G1 and later generations) by incubating tissue samples in 30 μL InstaGene Matrix (Bio-Rad, Hercules, CA, USA) at 56°C for 30 min and inactivating the enzyme at 100°C for 10 min.

Fragments of 300–500 bp spanning the sgRNA target sites were amplified using the primers (Table S1). The fragments were genotyped using gel electrophoresis, and potential mutant products were directly sequenced or cloned into vector pGEM-T Easy (Promega, Wisconsin, Madison, USA) for Sanger sequencing to identify the mutation.

### Quantitative real-time reverse transcription PCR

Head tissues of wild-type and *GR36a^-/-^* flies were dissected and immediately stored at −80°C. Total RNA was extracted with Trizol Reagent (Invitrogen) following the manufacturer’s protocol. First-strand cDNA was synthesized using the PrimeScript 1st Strand cDNA Synthesis Kit (Takara, Dalian, China) and specific primers designed using the online software, Primer 3 (http://primer3.ut.ee/, Table S1). Quantitative real-time reverse transcription PCR (qRT-PCR) was performed using a CFX Connect Real-Time System (Bio-Rad, Hercules, CA) with NovoStart SYBR PCR SuperMix kit (Novoprotein, Shanghai, China). Two reference genes,^41^ α*-tubulin* (GenBank: GU269902) and *RPS3* (GenBank: XM_011212815), were used selected to normalize the expression levels for the calculation in qBASE.^42^ Each experiment comprised 3 independent biological replicates and two technical replicates.

## Acknowledgments

This study was supported by funding from the National Natural Science Foundation of China (32472554, U21A20222, 32603742), 111 Project (B18044), and the China Agriculture Research System of MOF and MARA. Hongbo Jiang was supported by China Scholarship Council (CSC) for a visiting research stay in Richard Benton’s lab at University of Lausanne. Richard Benton was supported by the University of Lausanne, an ERC Advanced Grant (833548) and the Swiss National Science Foundation (310030_219185). We are grateful to Dr. John Carlson (Yale University) for the constructive advice on the behavioral assay.

## Author contributions

H.L., R.B., J.W, and H.J. conceived the study, designed experiments and interpreted data.

H.L. and Z.R. carried out behavioral assays, body extracts preparation and GCMS analysis.

F.C. and B.D. carried out calcium imaging. S.L., X.Z., and Y.P. carried out gene editing. H.L., Z.R., and F.C. performed out scanning electron microscopy experiments. H.L. and B.D. performed electrophysiological recordings. H.L., R.B., J.W, and H.J. wrote the manuscript. H.J. and J.W. provided the reagents and supervised the study.

---

**Figure S1.**
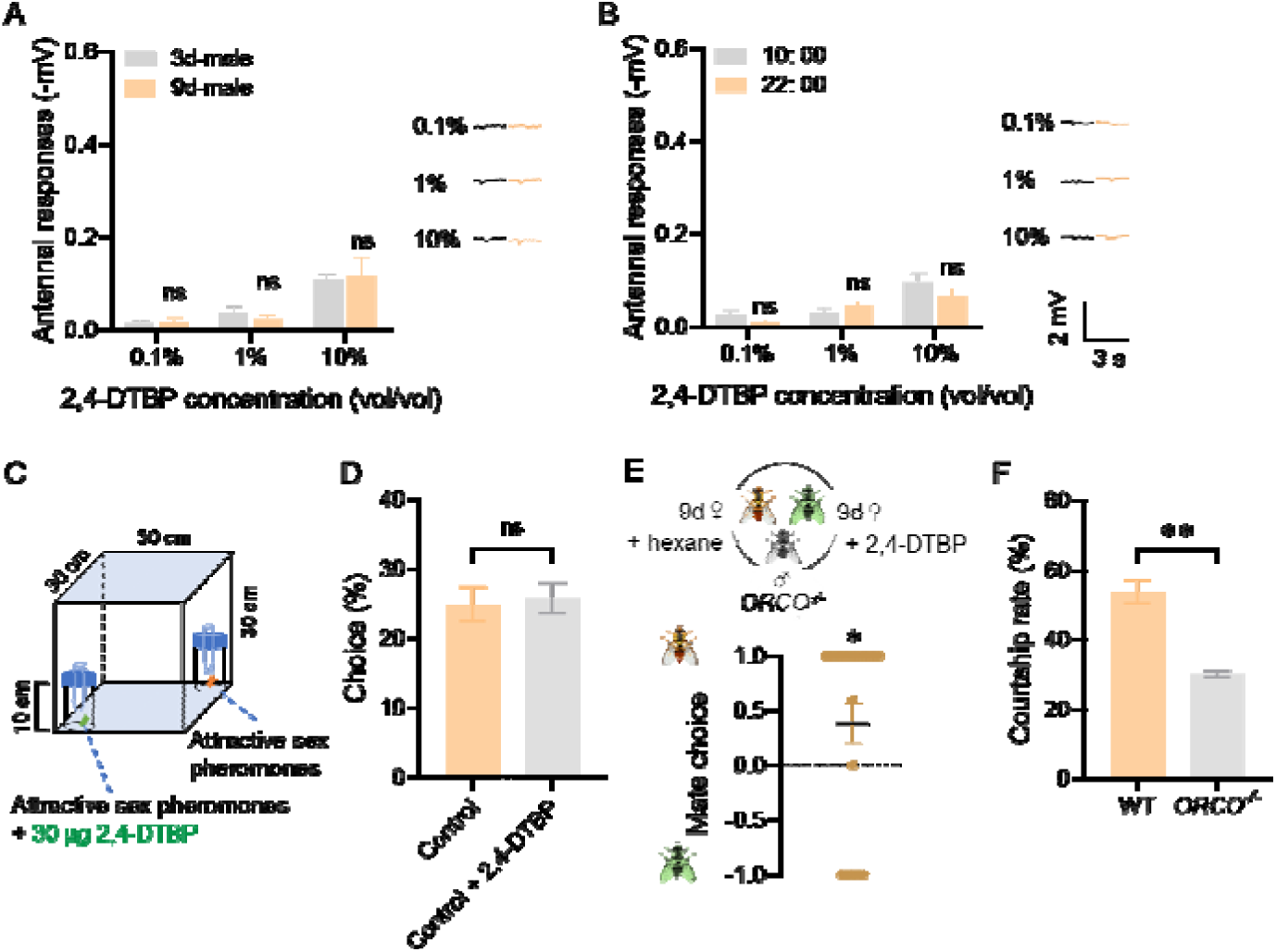
2,4-DTBP is not detected via the olfactory system. (*A*) Antennal responses to 2,4-DTBP of 3-day-old (immature) and 9-day-old (mature) males. (*B*) Antennal responses to 2,4-DTBP of mature males in the morning and evening. (Right) Representative electroantennography recordings. The courtship behavior of *B. dorsalis* has a circadian rhythm, occurring at dusk. The antennal responses of males to 2,4-DTBP remained very weak and showed no circadian rhythm. Data are means ± SE, *n* = 7 antennae for each condition. Unpaired *t* test. ns, not significant. (*C*) Schematic of the two-trap assay. (*D*) Behavioral responses of *B. dorsalis* to 2,4-DTBP as determined by a two-trap experiment. Flies showed no response to 2,4-DTBP. Groups of 40 adult males (9-day-old) were introduced into the cage, with three replicates per group. Attractive sex pheromones were a mixture of 400 μg EL, 140 μg EM and 80 μg EP (approximately equal to the amount of female sex pheromone from 20 mature females). 30 μg 2,4-DTBP is approximately equivalent to the amount in 20 immature females. Unpaired *t* test. (*E*) Mate choices of *ORCO* mutant males between 9-day-old and 9-day-old female perfumed with 1.5 μg 2,4-DTBP. *n* = 25. One sample *t* test was used to analyze male mate choice. (*F*) *ORCO* mutant males showed a reduced courtship rate compared with wild-type males. Data are means ± SE, *n* = 3. Unpaired *t* tests. \**P* < 0.05, \*\**P* < 0.01, ns, not significant.

**Figure S2.**
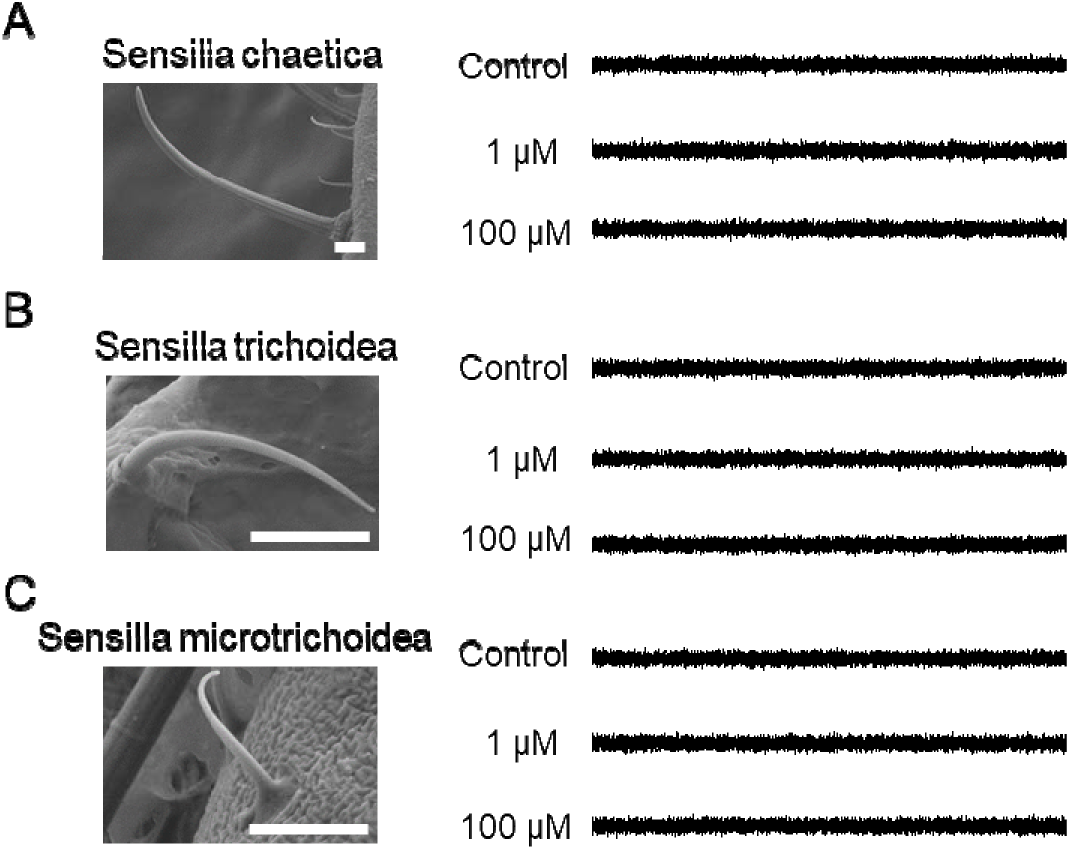
Three types of labellar sensilla showed no responses to 2,4-DTBP. (*A*–*C*) Electrophysiological responses of neurons within chaetic (*A*), trichoid (*B*), and microtrichoid sensilla (*C*). Scale bar, 4 μm.

**Figure S3.**
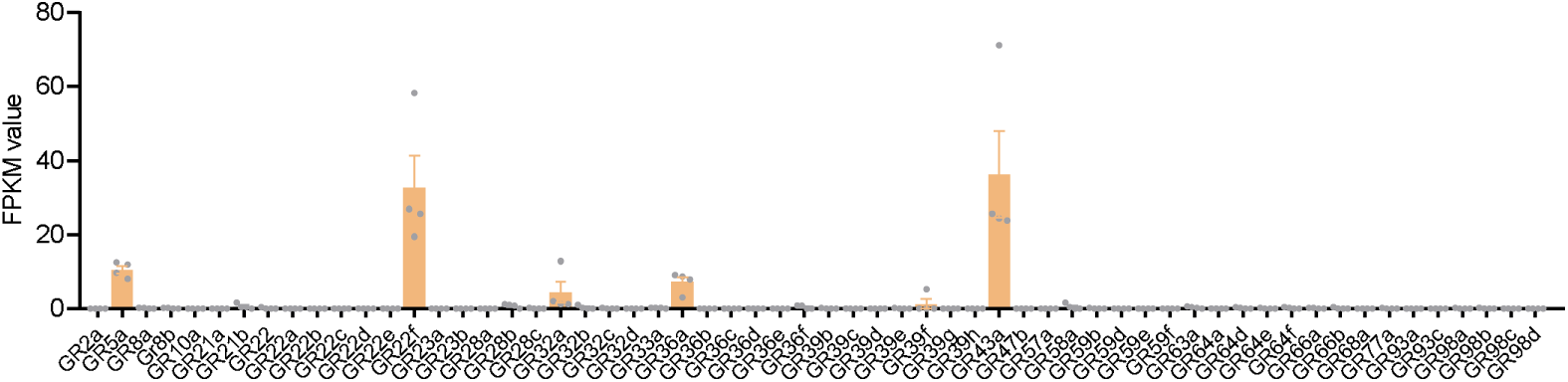
Expression levels of all gustatory receptor genes in the proboscis of *B. dorsalis*. Gustatory receptor genes with FPKM > 1 are shown as orange bars. Data are means ± SE, *n* = 3.

**Figure S4.**
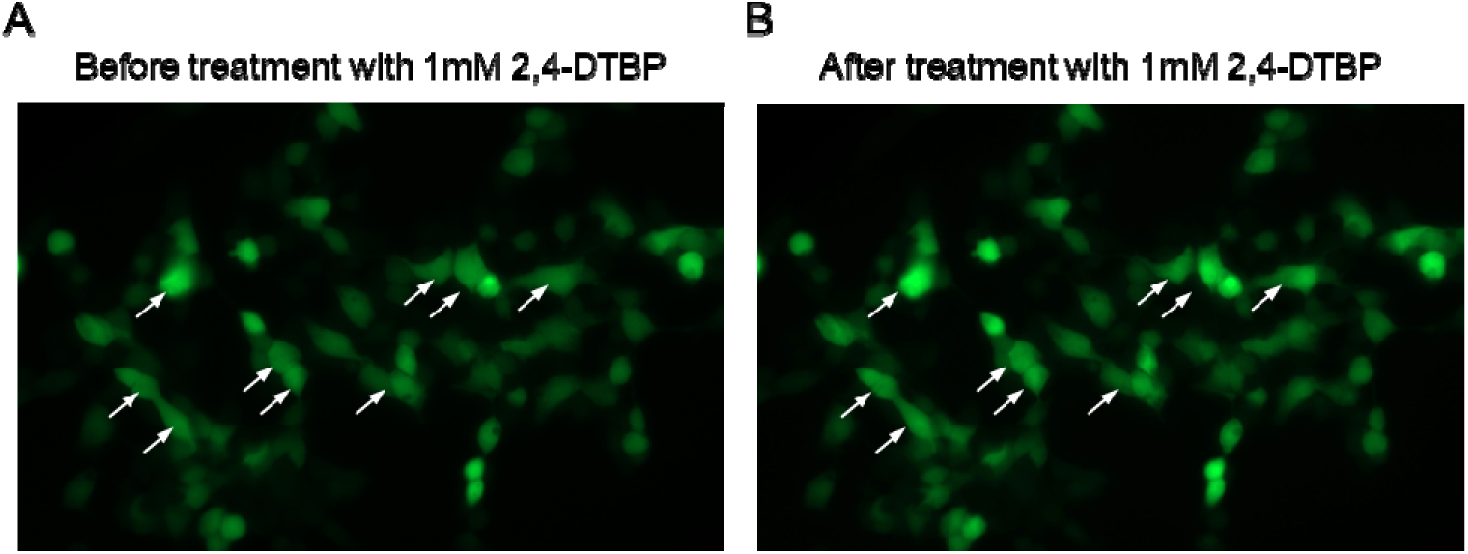
Representative fluorescence images of Fluo-4 AM-loaded GR36a-expressing HEK293T cells before (A) and after (B) treatment with 1 mM 2,4-DTBP. The white arrows point to cells showing distinct changes in fluorescence.

**Figure S5.**
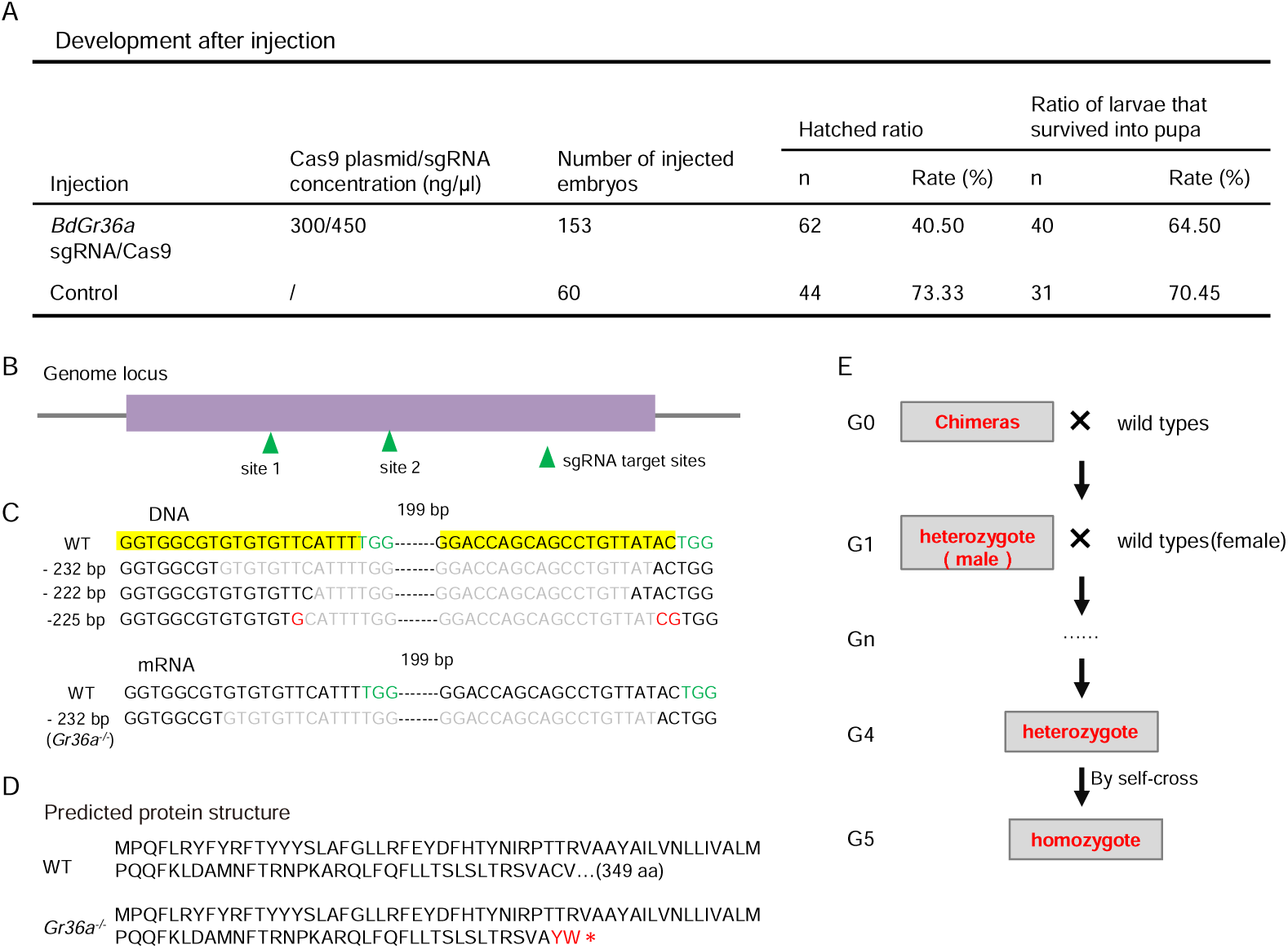
Generation of the *GR36a* null mutant via CRISPR/Cas9 system. (*A*) Embryonic development after microinjection. (*B*) Schematic of the *GR36a* gene, showing the single guide RNA (sgRNA) target sites. (*C*) The *GR36a* gene has only one exon, shown as a purple box. A 232-bp deletion was chosen for generation of *GR36a* null mutant flies. The protospacer adjacent motif (PAM) is highlighted in green. (*D*) Altered amino acid sequence in the *GR36a* null mutants compared to wild-type flies. (*E*) The screening strategy for *GR36a* null mutants.

**Figure S6.**
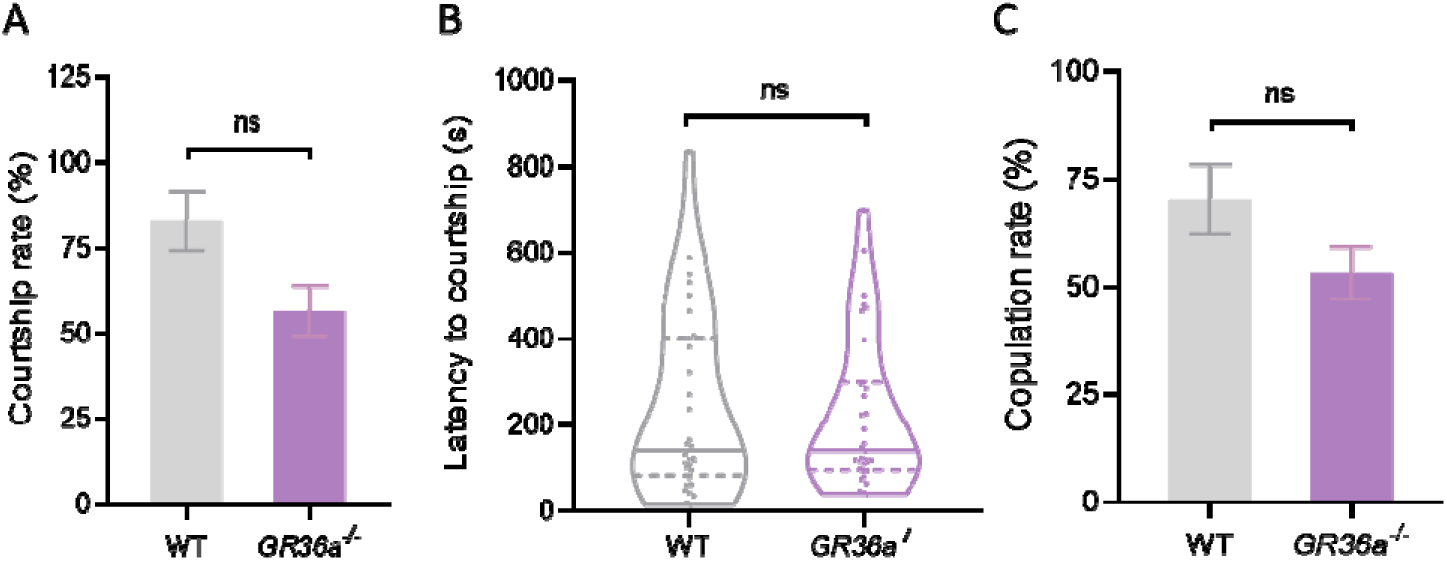
Knockout of *GR36a* did not affect courtship rate, latency to courtship, or copulation in *B. dorsalis*. (*A*) *GR36a* mutant flies had the same courtship rate as wild type flies. Data are means ± SE, *n* = 3. (*B*) *GR36a* mutant flies have the same latency to courtship as wild type flies. *n* =32 and 24. Kruskal–Wallis and post hoc Mann–Whitney U tests was applied. (*C*) *GR36a* mutant flies have the same copulation rate as wild type flies. Data are means ± SE, *n* = 3. Unpaired *t* tests were used for (A) and (C). ns, not significant.

**Table S1.**
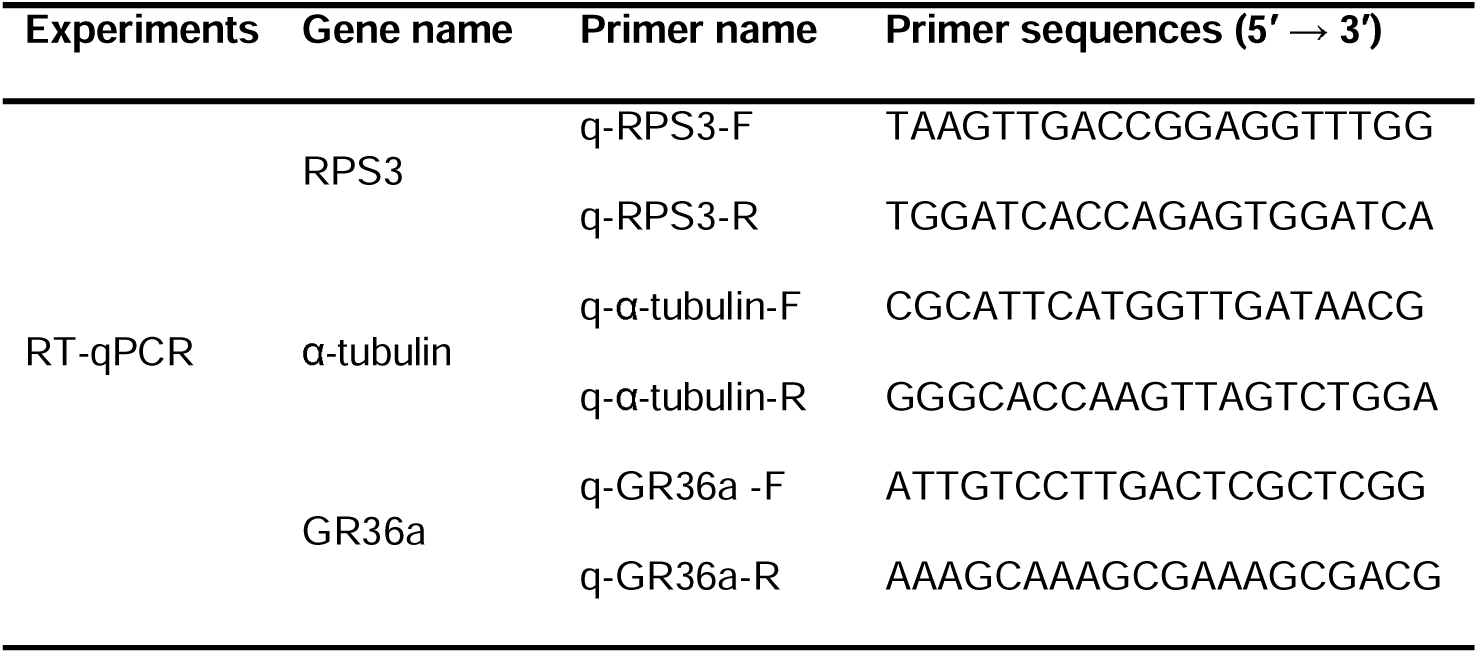
Primer sequences used in this study.

**Table S2.** Chemicals used in this study.

| **Order** | **Chemicals** | **Vendor** | **Purity** | **CAS#** |
|---|---|---|---|---|
| 1 | 2,4-Di-tert-butylphenol | Macklin | 99% | 96-76-4 |

## References

1. Khallaf, M.A., Cui, R., Weißflog, J., Erdogmus, M., Svatoš, A., Dweck, H.K.M., Valenzano, D.R., Hansson, B.S., and Knaden, M. (2021). Large-scale characterization of sex pheromone communication systems in *Drosophila*. Nat. Commun. 12, 4165. 10.1038/s41467-021-24395-z.

2. Shankar, S., Chua, J.Y., Tan, K.J., Calvert, M.E.K., Weng, R., Ng, W.C., Mori, K., and Yew, J.Y. (2015). The neuropeptide tachykinin is essential for pheromone detection in a gustatory neural circuit. eLife 4, e06914. 10.7554/eLife.06914.

3. Auer, T.O., and Benton, R. (2016). Sexual circuitry in *Drosophila*. Curr. Opin. Neurobiol. 38, 18–26. 10.1016/j.conb.2016.01.004.

4. Kamio, M., Yambe, H., and Fusetani, N. (2022). Chemical cues for intraspecific chemical communication and interspecific interactions in aquatic environments: applications for fisheries and aquaculture. Fish. Sci. 88, 203–239. 10.1007/s12562-021-01563-0.

5. Ghosal, R., Seshagiri, P.B., and Sukumar, R. (2012). Dung as a potential medium for inter-sexual chemical signaling in Asian elephants (Elephas maximus). Behav. Processes 91, 15–21. 10.1016/j.beproc.2012.04.010.

6. Pei, X., Fan, Y., Bai, Y., Bai, T., Schal, C., Zhang, Z., Chen, N., Li, S., and Liu, T. (2021). Modulation of fatty acid elongation in cockroaches sustains sexually dimorphic hydrocarbons and female attractiveness. PLoS Biol. 19, e3001330. 10.1371/journal.pbio.3001330.

7. Chen, N., Liu, Y., Fan, Y., Pei, X., Yang, Y., Liao, M., Zhong, J., Li, N., Liu, T., Wang, G., et al. (2022). A single gene integrates sex and hormone regulators into sexual attractiveness. Nat. Ecol. Evol. 6, 1180–1190. 10.1038/s41559-022-01808-w.

8. Ebrahim, S.A.M., Dweck, H.K.M., Weiss, B.L., and Carlson, J.R. (2023). A volatile sex attractant of tsetse flies. Science 379, eade1877. 10.1126/science.ade1877.

9. Seeholzer, L.F., Seppo, M., Stern, D.L., and Ruta, V. (2018). Evolution of a central neural circuit underlies *Drosophila* mate preferences. Nature 559, 564–569. 10.1038/s41586-018-0322-9.

10. Mori, K. (2008). Synthesis of all the six components of the female-produced contact sex pheromone of the German cockroach, *Blattella germanica* (L.). Tetrahedron 64, 4060–4071. 10.1016/j.tet.2008.02.040.

11. Chen, Y.Y., Zhang, Y.H., Ai, S.P., and Yi, X. (2023). Female semiochemicals stimulate male courtship but dampen female sexual receptivity. Proc. Natl. Acad. Sci. U.S.A. 120, e2311166120. 10.1073/pnas.2311166120.

12. Laffan, S.B., Posobiec, L.M., Uhl, J.E., and Vidal, J.D. (2018). Species comparison of postnatal development of the female reproductive system. Birth Defects Res. 110, 163–189. 10.1002/bdr2.1132.

13. Zhao, Z., Meng, T., Zhang, H., Hou, Y., Schatten, H., Wang, Z., and Sun, Q. (2021). Single-cell RNA sequencing reveals species-specific time spans of cell cycle transitions in early oogenesis. Hum. Mol. Genet. 30, 525–535. 10.1093/hmg/ddab048.

14. García-Roa, R., Faria, G.S., Noble, D.W.A., and Carazo, P. (2024). Condition-transfer maternal effects modulate inter-locus sexual conflict. Behav. Ecol. 35, arad108. 10.1093/beheco/arad108.

15. Ferrero, D.M., Moeller, L.M., Osakada, T., Horio, N., Li, Q., Roy, D.S., Cichy, A., Spehr, M., Touhara, K., and Liberles, S.D. (2013). A juvenile mouse pheromone inhibits sexual behaviour through the vomeronasal system. Nature 502, 368–371. 10.1038/nature12579.

16. Chang, H., Liu, Y., Ai, D., Jiang, X., Dong, S., and Wang, G. (2017). A pheromone antagonist regulates optimal mating time in the moth *Helicoverpa armigera*. Curr. Biol. 27, 1610–1615.e1613. 10.1016/j.cub.2017.04.035.

17. Zhao, Z.H., Carey, J.R., and Li, Z.H. (2024). The global epidemic of *Bactrocera* pests: Mixed-species invasions and risk assessment. Annu. Rev. Entomol. 69, 219–237. 10.1146/annurev-ento-012723-102658.

18. Wan, F., and Yang, N. (2016). Invasion and management of agricultural alien insects in China. Annu. Rev. Entomol. 61, 77–98. 10.1146/annurev-ento-010715-023916.

19. Zhang, Q., Dou, W., Taning, C.N.T., Yu, S.-S., Yuan, G., Shang, F., Smagghe, G., and Wang, J. (2022). miR-309a is a regulator of ovarian development in the oriental fruit fly *Bactrocera dorsalis*. PLoS Genet. 18, e1010411. 10.1371/journal.pgen.1010411.

20. Seong, K.-H., Uemura, T., and Kang, S. (2023). Road to sexual maturity: Behavioral event schedule from eclosion to first mating in each sex of *Drosophila melanogaster*. iScience 26, 107502. 10.1016/j.isci.2023.107502.

21. Xu, L., Jiang, H., Tang, K., Yan, Y., Schetelig, M.F., and Wang, J. (2022). CRISPR-mediated mutagenesis of the odorant receptor co-receptor (Orco) gene disrupts olfaction-mediated behaviors in *Bactrocera dorsalis*. Insect Sci. 29, 1275–1286. 10.1111/1744-7917.12997.

22. Fan, P., Manoli, Devanand S., Ahmed, Osama M., Chen, Y., Agarwal, N., Kwong, S., Cai, Allen G., Neitz, J., Renslo, A., Baker, Bruce S., and Shah, Nirao M. (2013). Genetic and neural mechanisms that inhibit *Drosophila* from mating with other species. Cell 154, 89–102. 10.1016/j.cell.2013.06.008.

23. Dong, B., Li, H., Guo, H., Kou, R., Liang, C., Wang, J., and Jiang, H. (2024). The gustatory receptor BdorGr43a mediated sucrose preference in the feeding of *Bactrocera dorsalis*. Int. J. Biol. Macromol. 282, 136774. 10.1016/j.ijbiomac.2024.136774.

24. Sung, H.Y., Jeong, Y.T., Lim, J.Y., Kim, H., Oh, S.M., Hwang, S.W., Kwon, J.Y., and Moon, S.J. (2017). Heterogeneity in the *Drosophila* gustatory receptor complexes that detect aversive compounds. Nat. Commun. 8, 1484. 10.1038/s41467-017-01639-5.

25. Bernet, M., and von Philipsborn, A.C. (2026). Female acoustic signaling of sexual immaturity depresses male courtship in *Drosophila*. eLife. 15, RP112984. 10.7554/eLife.112984.1.

26. Miyamoto, T., and Amrein, H. (2008). Suppression of male courtship by a *Drosophila* pheromone receptor. Nat. Neurosci. 11, 874–876. 10.1038/nn.2161.

27. Varsha, K.K., Devendra, L., Shilpa, G., Priya, S., Pandey, A., and Nampoothiri, K.M. (2015). 2,4-Di-tert-butyl phenol as the antifungal, antioxidant bioactive purified from a newly isolated *Lactococcus* sp. Int. J. Food Microbiol. 211, 44–50. 10.1016/j.ijfoodmicro.2015.06.025.

28. Zhao, F., Wang, P., Lucardi, R.D., Su, Z., and Li, S. (2020). Natural sources and bioactivities of 2,4-Di-Tert-Butylphenol and its analogs. Toxins 12, 35. 10.3390/toxins12010035.

29. Ren, L., Ma, Y., Xie, M., Lu, Y., and Cheng, D. (2021). Rectal bacteria produce sex pheromones in the male oriental fruit fly. Curr. Biol. 31, 2220–2226. 10.1016/j.cub.2021.02.046.

30. He, M., Chen, H., Yang, X., Gao, Y., Lu, Y., and Cheng, D. (2022). Gut bacteria induce oviposition preference through ovipositor recognition in fruit fly. Commun. Biol. 5, 1–10. 10.1038/s42003-022-03947-z.

31. Li, H., Ren, L., Xie, M., Gao, Y., He, M., Hassan, B., Lu, Y., and Cheng, D. (2020). Egg-surface bacteria are indirectly associated with oviposition aversion in *Bactrocera dorsalis*. Curr. Biol. 30, 4432–4440. 10.1016/j.cub.2020.08.080.

32. Yuan, J., Nie, L., Shang, L., Jia, Z., Shan, S., Zhang, X., Shi, L., Zeng, Y., Hong, B., Cheng, X., et al. (2026). Microbial signaling coordinates group oviposition and predator defense in migratory locusts. Cell, 1–17. 10.1016/j.cell.2026.08.050.

33. Han, W., Lu, T., Xie, W., Yuan, J., Lu, C., Shang, L., Wang, G., Hansson, B.S., and Chang, H. (2026). Injury-induced signalling coordinates immunity and cannibalism in locusts. Nature. 10.1038/s41586-026-11297-7.

34. Ma, B., Chang, H., Guo, M., Ai, D., Wang, J., Chen, R., Liu, X., Ren, B., Hansson, B.S., and Wang, G. (2025). Yeast-derived volatiles orchestrate an insect-yeast mutualism with oriental armyworm moths. Nat. Commun. 16, 1479. 10.1038/s41467-025-56354-3.

35. Shen, G.M., Dou, W., Huang, Y., Jiang, X.Z., Smagghe, G., and Wang, J. (2013). In silico cloning and annotation of genes involved in the digestion, detoxification and RNA interference mechanism in the midgut of *Bactrocera dorsalis* [Hendel (Diptera: Tephritidae)]. Insect Mol. Biol. 22, 354–365. 10.1111/imb.12026.

36. Li, H., Huang, X., Yang, Y., Chen, X., Yang, Y., Wang, J., and Jiang, H. (2022). The short neuropeptide F receptor regulates olfaction-mediated foraging behavior in the oriental fruit fly *Bactrocera dorsalis* (Hendel). Insect Biochem. Mol. Biol. 140, 103697. 10.1016/j.ibmb.2021.103697.

37. Baik, L.S., Talross, G.J.S., Gray, S., Pattisam, H.S., Peterson, T.N., Nidetz, J.E., Hol, F.J.H., and Carlson, J.R. (2024). Mosquito taste responses to human and floral cues guide biting and feeding. Nature 635, 639–646. 10.1038/s41586-024-08047-y.

38. Dweck, H.K.M., and Carlson, J.R. (2023). Diverse mechanisms of taste coding in *Drosophila*. Sci. Adv. 9, eadj7032. 10.1126/sciadv.adj7032.

39. Li, H., Dong, B., Peng, Y., Luo, H., Ou, X., Ren, Z., Park, Y., Wang, J., and Jiang, H. (2025). The neuropeptide sulfakinin is a peripheral regulator of insect behavioral switch between mating and foraging. eLife 13, RP100870. 10.7554/eLife.100870.

40. Xiao, A., Cheng, Z., Kong, L., Zhu, Z., Lin, S., Gao, G., and Zhang, B. (2014). CasOT: a genome-wide Cas9/gRNA off-target searching tool. 30, 1180–1182. 10.1093/bioinformatics/btt764.

41. Shen, G.M., Jiang, H.B., Wang, X.N., and Wang, J.J. (2010). Evaluation of endogenous references for gene expression profiling in different tissues of the oriental fruit fly *Bactrocera dorsalis* (Diptera: Tephritidae). BMC Mol. Biol. 11. 10.1186/1471-2199-11-76.

42. Hellemans, J., Mortier, G., De Paepe, A., Speleman, F., and Vandesompele, J. (2007). qBase relative quantification framework and software for management and automated analysis of real-time quantitative PCR data. Genome Biol. 8, R19. 10.1186/gb-2007-8-2-r19.

